# *E. coli* DnaX clamp-loaders mediate distinct clamp fates

**DOI:** 10.64898/2026.12.07.772111

**Authors:** Gabriella N. L. Chua, Nina Y. Yao, Dan Zhang, Bryce J. Katch, Roxana E. Georgescu, Shixin Liu, Michael E. O’Donnell

**Affiliations:** Laboratory of DNA Replication, The Rockefeller University, New York, NY, 10065, USA; Howard Hughes Medical Institute, The Rockefeller University, New York, NY, 10065, USA; Laboratory of Nanoscale Biophysics and Biochemistry, The Rockefeller University, New York, NY, 10065, USA

## Abstract

DNA sliding clamps are essential for processive DNA synthesis and genome maintenance across all domains of life. In *E. coli*, the loading of β clamp (β) onto DNA is catalyzed by the full-length DnaX clamp-loader, τ-complex, which binds the DnaB helicase and DNA polymerase III (Pol III) to form replisomes with an attached clamp-loader. However, due to a programmed frameshift, a truncated form of DnaX generates an alternative clamp-loader, γ-complex, which does not interact with the helicase or polymerase. The functional advantage of a two-clamp-loader system, if any, remains unclear. Using a single-molecule platform to visualize the clamp loading behaviors of τ- and γ-complex on DNA, we show γ-complex loads β to freely diffuse on duplex DNA, while τ-complex, when bound to Pol III, obligatorily commits clamp-loading to DNA synthesis and consequently does not load free β. Clamp-polymerase coupling is crucial for efficient clamp usage and fill-in, as uncoupled clamp-loading and polymerization is deficient for DNA synthesis. On the other hand, freely diffusing β loaded by γ-complex is capable of associating with various polymerases at the 3’ junction. Our findings demonstrate the DnaX clamp-loaders are functionally distinct, suggesting that they mediate different clamp fates for genome replication and maintenance, respectively.

## INTRODUCTION

DNA sliding clamps are master coordinators of genome replication and maintenance across all domains of life. Clamps, by virtue of their closed-ring architecture, must overcome a topological barrier to be loaded onto DNA, which is achieved by a specialized ATP-consuming clamp-loader complex [1–3]. In *Escherichia coli*, the homodimeric β clamp is loaded onto DNA by the τ-complex (τ_3_δδ’χψ), a clamp-loader assembly that uses ATPase activity to open the ring and deposit it onto a 3’ recessed primer-template junction [3].

In *E. coli*, the clamp-loading τ-complex harbors a C-terminal 24-kDa region that directly binds the replicative helicase, DnaB and the α subunit of Pol III [4, 5]. Thus, τ-complex spontaneously assembles into a clamp-loading/polymerase complex (Pol III-τ-complex) [6]. This is distinct from eukaryotes wherein the RFC clamp-loader and replicative polymerase remain separate.

In cells, the τ protein is derived from the full-length DnaX gene. However, due to a programmed ribosomal frameshift, a truncated version of the protein, γ, is also produced [7]. Notably, the γ protein lacks the 24-kDa C-terminal region that is required for DnaB helicase and Pol III binding [7, 8]. Nevertheless, γ retains the N-terminal AAA+ ATPase clamp-loading region, and thus γ-complex (γ_3_δδ’χψ) is an active clamp-loader [6, 9]. Since the γ and τ proteins are synthesized at a ratio of approximately one-to-one in vivo [7], they have historically been viewed as interchangeable within the replisome [6, 10]. For example, the Pol III-clamp-loader can contain a mixed γ/τ population such as two copies of τ and one copy of γ, resulting in the binding of two polymerases rather than three [11]. However, we have previously shown that the addition of γ and τ along with δ, δ’, χ, ψ, and Pol III results in two distinct assemblies, γ-complex and Pol III-τ-complex, with no mixing of γ/τ in either assembly [12]. Furthermore, single-molecule studies in vivo have found predominantly three Pol III molecules at the replication fork [13]. Therefore, we propose that γ forms a clamp-loader that exists separate from the replication fork.

The proposal of two distinct clamp-loaders in *E. coli* mirrors the four distinct RFC clamp-loaders discovered in eukaryotes, each of which service different genomic functions including replication and repair [14, 15]. Nevertheless, the function of the γ-complex remains mysterious. Previous studies have shown that γ is non-essential for *E. coli* cells under normal growth conditions [8]. However, γ-deficient strains become sensitive to UV irradiation compared to wild-type [11], which suggests a function of the γ protein in DNA repair. These findings are consistent with the hypothesis that the γ and τ clamp-loaders assume different functions, one of which is essential for normal growth (τ-complex) and the other playing a role under conditions of stress (γ-complex).

In this study, we used single-molecule correlative force and fluorescence microscopy to directly visualize and compare the clamp-loading behaviors of γ- and τ-complex. We found γ-complex loads clamps onto DNA whereupon they freely slide away from the 3’ end. In the absence of Pol III, both clamp-loaders share similar loading activities. However, τ-complex, when bound to Pol III, loads clamps that do not freely diffuse away from the 3’ junction and are instead immediately coupled to DNA synthesis, committing clamps to Pol III-mediated DNA replication. In contrast, clamps loaded by γ-complex freely diffuse along DNA, are not obligatorily committed to the replicative Pol III, and can associate with translesion synthesis (TLS) DNA polymerases at the 3’ junction. Our findings provide evidence that the γ and τ clamp-loaders are functionally distinct, as they mediate different clamp fates and may serve different genomic processes.

## RESULTS

### γ-complex loads clamps that freely diffuse on duplex DNA

To study the dynamics of β clamp on DNA, we fluorescently labeled it with a LD555 fluorophore. We then visualized its behavior on a 5-kilobase (kb) gapped DNA substrate containing both 3’ and 5’ recessed DNA ends in the presence of *E. coli* γ-complex and the single-stranded (ss) DNA binding protein (SSB) (**Figure 1A**). The tether was held at ∼1.5 piconewton (pN) of tension. We observed clear β signals on the DNA in the presence of γ-complex and ATP (**Figures 1B and S1A**), whereas the signal was absent when either the clamp-loader or ATP was omitted (**Figures S1B and S1C**). Clamp signals appeared most frequently at the 3’ junction and along its adjacent double-stranded (ds) DNA arm, consistent with the 20-fold higher efficiency of 3’ over 5’ clamp-loading by γ-complex previously observed in ensemble assays [16].

**Figure 1.**
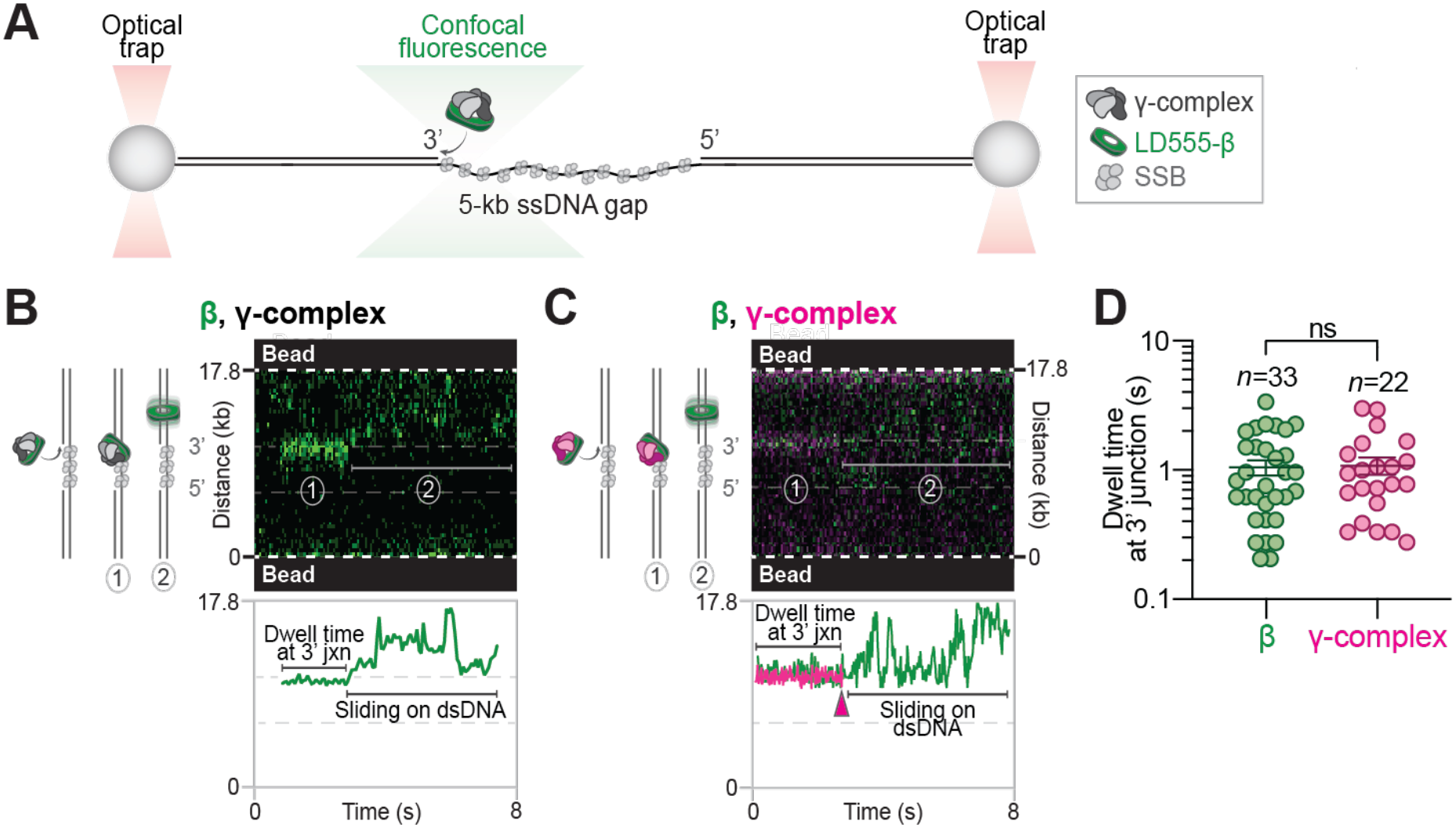
γ-complex loads β clamps that freely diffuse on duplex DNA. **A)** Schematic of the experimental setup. A single DNA molecule containing a 5-kb ssDNA gap flanked by two 6.5-kb dsDNA arms was tethered between a pair of optically trapped beads through biotin-streptavidin linkage. The tether was held at ∼1.5 pN and moved to a channel containing 1 nM LD555-β clamp, 1 nM γ-complex, 100 nM SSB, and 1 mM ATP, and the behavior of β was imaged via scanning confocal fluorescence microscopy. **B)** A schematic (left) and representative kymograph (right) with extracted green trajectory (bottom) showing a clamp-loading event on the gapped DNA tether when incubated with LD555-β clamp, γ-complex, and SSB. The stages of the reaction are annotated. **C**) A schematic (left) and representative kymograph (right) with extracted green and pink trajectories (bottom) showing a clamp-loading event by γ-complex on the gapped DNA tether when incubated with LD555-β clamp, LD655-γ-complex, and SSB. **D**) Dwell times of LD555-β clamp or LD655-γ-complex at the 3’ junction of the gap. *n* denotes number of individual β or γ-complex trajectories. Bars represent mean ± SEM.

We observed that β resided at the 3’ junction for some time prior to exhibiting diffusive motions on dsDNA (see region 1 in **Figures 1B and S1A**). We postulated that the 3’ junction binding was caused by γ-complex holding the clamp at the 3’ junction before dissociating and releasing the clamp to slide on duplex DNA. To test this, we labeled γ-complex with an LD655 fluorophore and observed γ-complex (pink) and β (green) colocalized at the 3’ junction (**Figure 1C**). As soon as the γ-complex signal disappeared, indicative of its dissociation from the DNA, β began to diffuse on dsDNA (**Figure 1C**). In support of this, the dwell times for β (1.0 ± 0.2 s [mean ± SEM for *n* = 33 events]) and γ-complex (1.1 ± 0.2 s [*n* = 22]) at the 3’ junction were similar (*p* = 0.6) (**Figure 1D**). Thus, γ-complex loads and holds the clamp at the junction for some time before dissociating, after which the clamp slides away. Biochemical studies indicate that the dissociation of the γ-complex is triggered by ATP hydrolysis [17, 18]. β was never observed to diffuse across the SSB-coated ssDNA gap (**Figures 1B, 1C and S1A**), indicating SSB serves as an efficient barrier to clamp sliding on ssDNA. Additionally, we did not observe co-diffusion of the clamp and clamp-loader on duplex DNA, which was distinct from our previously reported co-sliding observations of the eukaryotic clamp/clamp-loader pair, PCNA and RFC [19].

### γ- and τ-complex exhibit similar clamp-loading activity

Next, we employed an orthogonal bulk assay to probe clamp loading, which enables a more robust comparison of the β loading efficiency between γ- and τ-complexes than the low-throughput single-molecule assay. We generated pUC19 plasmid DNA containing a 91-nucleotide (nt) gap, which was of sufficient length to bind 2-3 SSB tetramers (**Figure 2A**) [20, 21]. We then incubated the 91-mer gapped plasmid with radiolabeled ^32^P-β, SSB, γ- or τ-complex, and ATP. The resulting DNA-bound or free protein complexes were separated by gel filtration and quantified by radioactivity (**Figure 2A**). Using a clamp:DNA ratio of 2:1, which yielded ∼1 loaded clamp per plasmid, we observed similar elution profiles for both γ- and τ-complex (**Figure 2A**). The area under the DNA-bound peak divided by the area under the DNA-unbound peak yielded similar values for both clamp-loaders (γ-complex: 2.78; τ-complex: 2.75), indicating similar loading efficiencies (**Figure 2A**). To test the efficiency of repeated loading events on the same plasmid, we increased the clamp:DNA ratio to 27:1, yielding ∼15 clamps per plasmid. Again, we observed similar loading efficiencies between both loaders (γ-complex: 2.57; τ-complex: 2.33) (**Figure 2B**). From these data, we conclude γ- and τ-complexes harbor similar inherent clamp-loading activities in isolation.

**Figure 2.**
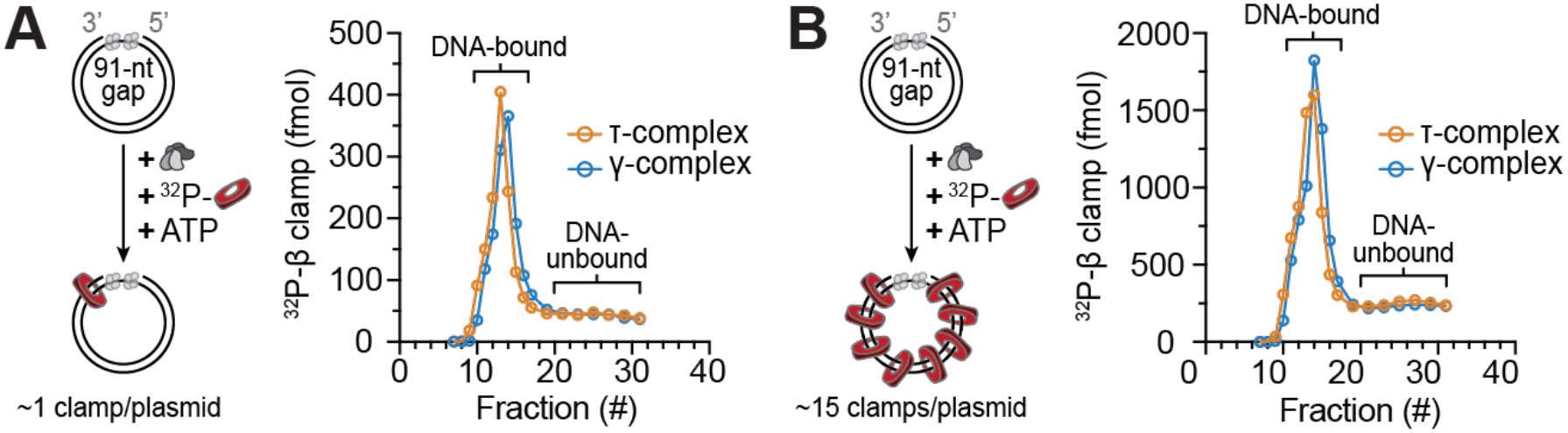
γ- and τ-complex exhibit similar clamp-loading activity. **A)** (Left) Schematic of gel filtration-based assay to load ∼1 radiolabeled ^32^P-β clamp per plasmid DNA containing a 91-nt ssDNA gap in the presence of γ-complex, SSB, and ATP. (Right) ^32^P-β clamp signal per fraction eluted by gel filtration for γ- and τ-complex showing DNA-bound and unbound species. **B**) Same as (**A**) but adjusted to load ∼15 clamps per plasmid DNA (see Methods).

### β loaded by the Pol III-τ-complex is committed to DNA synthesis

Since the τ-complex (but not the γ-complex) is a constitutive component of the bacterial replisome, we next investigated the behavior of β clamps loaded by the Pol III-τ-complex, which functions as a multi-component replicative machine that is responsible for both clamp loading and the subsequent DNA synthesis [1]. To this end, we incubated Pol III-τ-complex with the gapped DNA tether in the presence of LD555-β, SSB, ATP, and all four deoxyribonucleotide triphosphates (dNTPs) (**Figure 3A**). β signal appeared at the 3’ junction and then progressed unidirectionally along the path of fill-in towards the 5’ junction (see region 3 in **Figure 3B**). Since the unidirectional movement of the clamp was accompanied by a decrease in the associated force along the tether when the distance between optical traps was fixed (blue box in **Figure 3B**) due to the conversion from SSB-coated ssDNA to dsDNA, we conclude that the clamp was loaded onto DNA and then remained bound to the replication machinery during DNA synthesis.

**Figure 3.**
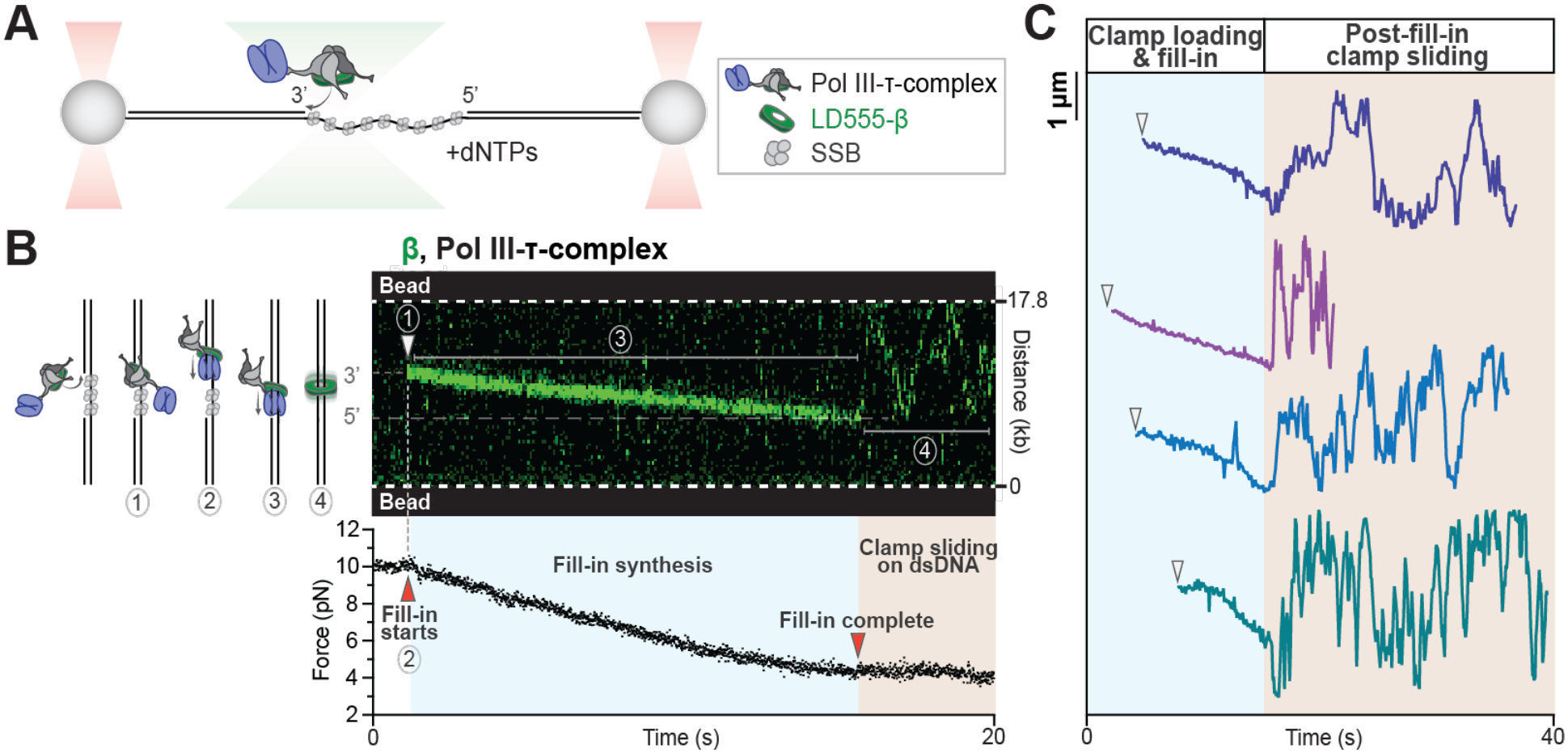
β loaded by Pol III-τ-complex is committed to polymerase uptake and subsequent DNA synthesis. **A)** Schematic of the experimental setup. A single 5-kb gapped DNA tether was moved to a channel containing 1 nM LD555-β clamp, 1 nM Pol III-τ-complex, 100 nM SSB, 1 mM ATP, and 75 μM dNTPs. The behavior of β clamp was imaged via scanning confocal fluorescence microscopy. Fill-in activity was monitored by changes to the DNA tension as the trap positions were fixed at constant distance. **B**) A schematic (left), example kymograph (right) and the associated force (bottom) as a function of time when incubated with LD555-β clamp, Pol III-τ-complex, and SSB. The white arrow denotes the first moment β clamp signal was detected at the 3’ junction of the gap. The stages of the reaction are annotated. **C**) Representative LD555-β clamp trajectories that were extracted during reactions on four individual tethers. Trajectories were aligned to the time of fill-in completion, and the white arrows denote the first moment β clamp signal was detected on the 3’ junction of the gap.

Notably, we observed that in 8 out of 9 tethers, β did not exhibit diffusive movements along dsDNA prior to the start of DNA synthesis (see regions 1 and 2 in **Figure 3B**), in contrast to its behavior when it was loaded onto DNA by the γ-complex (**Figure 1**). Instead, β was loaded at the 3’ junction and then progressed unidirectionally along the path of fill-in (white arrows in **Figures 3B, 3C, and S2**). These findings indicate that τ-complex, when bound to Pol III, does not frequently load clamps that are uncoupled from Pol III activity. Rather, it facilitates a handoff between the loaded clamp and the DNA polymerase to effectively couple clamp-loading to DNA synthesis.

Additionally, in 9 out of 9 tethers, clamp sliding occurred after the entire gap was filled in (**Figures 3B, 3C, and S2**), consistent with biochemical studies [22]. Therefore, freely sliding clamps can be generated by Pol III-τ-complex, but only when the ssDNA gap is filled in, upon which Pol III presumably releases β and dissociates from the DNA.

### Clamp-polymerase coupling facilitates efficient clamp usage for synthesis

We next explored the functional relevance of a system that tightly couples clamp-loading to DNA synthesis for replication. To assess this, we compared fill-in reactions performed by the Pol III-τ-complex (**Figure 4A**) with those performed by Pol III and γ-complex (**Figure 4B**), the latter of which represents a scenario wherein clamp-loading and DNA synthesis are performed by polymerase and clamp-loader entities that are physically detached. We observed that for reactions with the separated Pol/clamp loader system, there was an extended delay (120 ± 39 s [*n* = 4]) between the initial clamp-loading event and the start of fill-in (see green box and *t*_lag_ in **Figure 4B**), in drastic contrast to the scenario for the Pol III-τ-complex, which initiated fill-in almost immediately after clamp-loading (1.2 ± 0.5 s [*n* = 9]) (**Figure 4A**).

**Figure 4.**
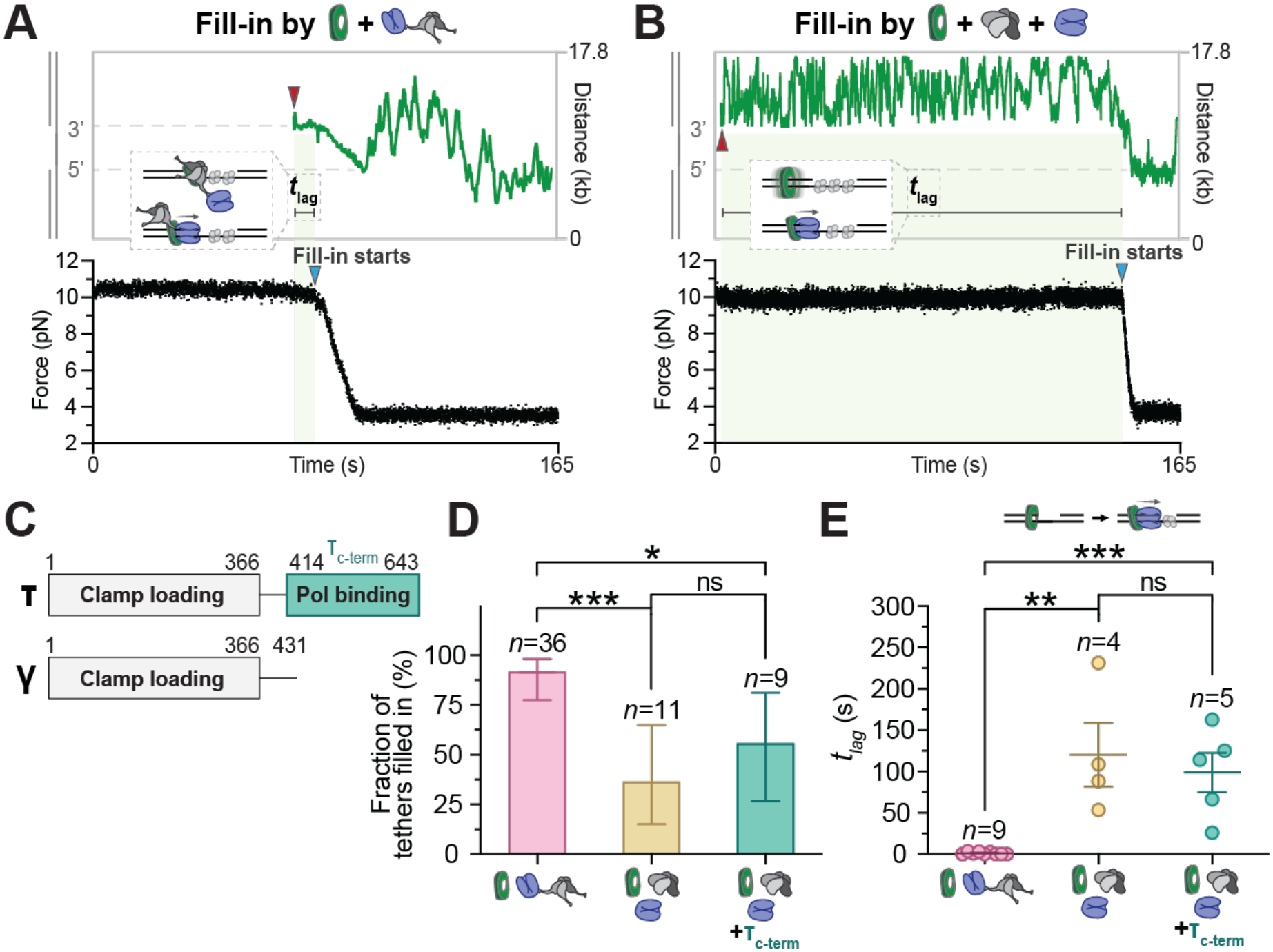
Clamp-polymerase coupling facilitates efficient clamp usage for synthesis. **A)** Example LD555-β clamp trajectory extracted from the kymograph (top) and the associated force (bottom) as a function of time during a fill-in reaction with 1 nM LD555-β clamp, 1 nM Pol III-τ-complex, 100 nM SSB, 1 mM ATP, and 75 μM dNTPs. Green box denotes lag time between initial β clamp signal at the 3’ junction (red arrow) and the start of fill-in (when the force initially decreases, blue arrow). **B**) Same as (**A**) but for a fill-in reaction with 1 nM γ-complex and 1 nM Pol III instead of Pol III-τ-complex. **C**) Domain structure of τ and γ proteins with the τ_c-term_ region highlighted. **D**) Fraction of gapped DNA tethers that exhibited at least 200 nt of fill-in synthesis within 300 s when incubated with LD555-β clamp and 1 nM of: Pol III-τ-complex (pink), γ-complex and Pol III (yellow), or γ-complex, Pol III, and τ_c-term_ (teal). *n* denotes number of individual tethers examined. Error bars represent 95% confidence intervals using bootstrapping. **E**) Lag times between initial β clamp signal at the 3’ junction and the start of fill-in for the same conditions described in (**D**). *n* denotes number of individual tethers examined. Bars represent mean ± SEM.

We then performed fill-in reactions using Pol III and γ-complex but complemented with an equal concentration of the 24-kDa C-terminal region of the τ protein, which contains the helicase and polymerase binding region (τ_c-term_) (**Figure 4C**). This condition served to test whether τ_c-term_ by itself can rescue the delay between clamp-loading and the onset of fill-in synthesis. We observed the fraction of tethers that exhibited at least 200 nt of fill-in within a given time window of 300 s was significantly lower when incubated with Pol III, γ-complex, and β compared to Pol III-τ-complex and β (**Figure 4D**). The addition of τ_c-term_ to the Pol III and γ-complex system increased the fraction slightly but did not raise it to the level exhibited by the Pol III-τ-complex (**Figure 4D**). In addition, the lag time in the presence of τ_c-term_ (99 ± 24 s [*n* = 5]) was still significantly longer than that for Pol III-τ-complex (**Figure 4E**). This result indicates that mixing τ_c-term_ with γ-complex and Pol III at the concentrations used is not functionally equivalent to the intact Pol III-τ-complex.

These data indicate that when the clamp-loader and DNA polymerase are physically detached, the polymerase cannot efficiently recruit a clamp for synthesis, indicating a lack of spatiotemporal coordination at the 3’ terminus. We propose that Pol III-τ-complex solves this problem by physically linking the loader and polymerase, ensuring timely handoff of the clamp. To further test this hypothesis, we assessed gap fill-in synthesis by Pol III-τ-complex under conditions in which clamp-loading and DNA synthesis were not allowed to couple even in the presence of Pol III-τ-complex. To achieve this, we moved the gapped DNA tether into a channel containing β, γ-complex, SSB, and ATP. Once clamps were seen diffusing (and therefore loaded) along the 3’ dsDNA arm, we moved the tether into a separate channel with Pol III-τ-complex, ATP, and dNTPs but without free β in solution, thus precluding de novo β loading (**Figure S3A**). In this setup, Pol III-τ-complex must utilize a pre-loaded clamp that is freely sliding on DNA for gap fill-in. We found that the fraction of tethers exhibiting fill-in was significantly lower for reactions where the clamp was pre-loaded compared to those where Pol III-τ-complex engaged in clamp loading (**Figure S3B**). This result supports our model that clamp-polymerase coupling by Pol III-τ-complex is critical for ensuring efficient clamp usage for fill-in synthesis by Pol III.

### Freely diffusing β can engage non-replicative DNA polymerases at the 3’ junction

Given that the clamps loaded by Pol III-τ-complex are obligatorily committed to DNA synthesis by Pol III, we sought to gain insight into the functional role of freely diffusing clamps loaded by γ-complex. In particular, we hypothesized that β loaded by γ-complex may be used to engage non-replicative polymerases for processes such as translesion synthesis (TLS). To test this hypothesis, we utilized a DNA tether containing a 100-nt gap. The gapped DNA was first moved to a channel containing LD555-β, γ-complex, SSB, and ATP, which yielded clamps that diffused along the 3’ dsDNA arm as expected (**Figure 5A**). First, as a control, we observed short residence times of the clamp at the gap position in the absence of any polymerase (**Figure 5A**), which we interpret to be 3’ junction binding events, similar to what we observed on the longer 5-kb gapped DNA tether (**Figure 1**). We then performed this assay in the presence of the replicative Pol III (**Figure 5B**), or non-replicative polymerases Pol II (**Figure 5C**) or Pol IV (**Figure 5D**). Pol II and IV are specialized TLS polymerases that can extend a 3’ end past template DNA damage sites [23]. We supplied only two out of the four required dNTPs in these assays to stall the polymerase near the 3’ junction, which enabled us to measure clamp-polymerase association at the 3’ junction without the complication of varied DNA synthesis rates associated with different polymerases. The addition of each of these polymerases generated much longer junction binding events of β, which we interpret as the polymerase localizing to the 3’ junction and engaging the clamp (**Figures 5B-5D**). The average residence time of β at the gap position was significantly longer in the presence of any polymerase (Pol III: 3.0 ± 0.4 s [*n* = 221]; Pol II: 1.9 ± 0.2 s [*n* = 212]; Pol IV: 2.4 ± 0.4 s [*n* = 122]) than in the absence of any polymerase (0.86 ± 0.05 s [*n* = 241]) (**Figure 5E**). These measurements indicate that freely diffusing clamps loaded by γ-complex can be taken up by non-replicative polymerases at the 3’ junction to commence DNA synthesis for lesion bypass and damage repair, a function distinct from the replicative function of clamps loaded by Pol III-τ-complex.

**Figure 5.**
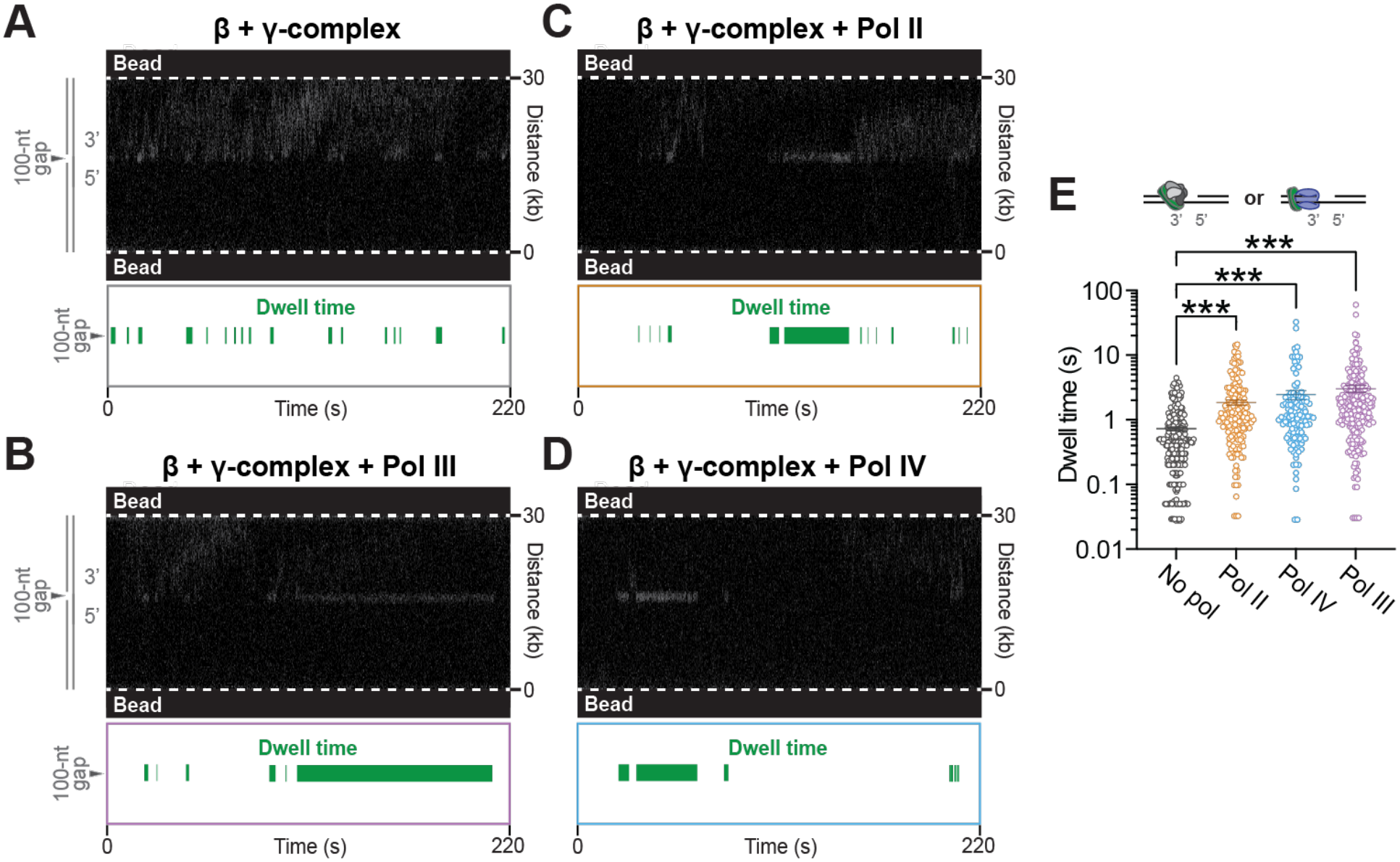
β loaded by γ-complex can engage non-replicative DNA polymerases at the 3’ junction. **A)** (Top) An example kymograph of a 100-nt gapped DNA tether incubated with 1 nM LD555-β clamp, 1 nM γ-complex, 100 nM SSB, and 1 mM ATP. (Bottom) Extracted dwell times of β clamp residing at the gap position. **B-D**) Same as (**A**) but in the presence of 1 nM Pol III (**B**), Pol II (**C**), or Pol IV (**D**). **E**) Dwell times of β clamp bound to the 3’ gap junction in the absence of polymerase or in the presence of Pol II, IV, or III. Circles represent individual dwell times (No pol: *n* = 241, Pol II: *n* = 212, Pol IV: *n* = 122, Pol III: *n* = 221). Bars represent mean ± SEM.

## DISCUSSION

Through direct real-time visualization, our data reveal that although the γ- and τ-complexes exhibit similar clamp-loading activities in isolation, the Pol III-bound τ-complex directs clamps that are committed to DNA synthesis by Pol III. In contrast, the γ-complex loads clamps that can be used by non-replicative factors, including TLS polymerases. Notably, the functions of the two clamp-loaders are optimized for their uses and are not readily interchangeable. Clamps loaded by τ-complex are dedicated to uptake by the replicative Pol III and become free only when Pol III finishes the fill-in of a DNA gap, whereas clamps loaded by γ-complex are not readily taken up by the Pol III-τ-complex. We presume this is because clamp-loading events generated by γ-complex are spatiotemporally uncoupled with polymerase localization at the 3’ terminus. Based on these findings, we propose that γ- and τ-complexes direct clamp loading for distinct genomic processes (**Figure 6**). Considering eukaryotes harbor four RFC clamp-loaders, each differing by a single subunit and operating to achieve distinct cellular functions (e.g. replication, repair, clamp-unloading) [15, 24], it is conceivable that some bacteria like *E. coli* would employ a similar strategy to satisfy distinct cellular demands.

**Figure 6.**
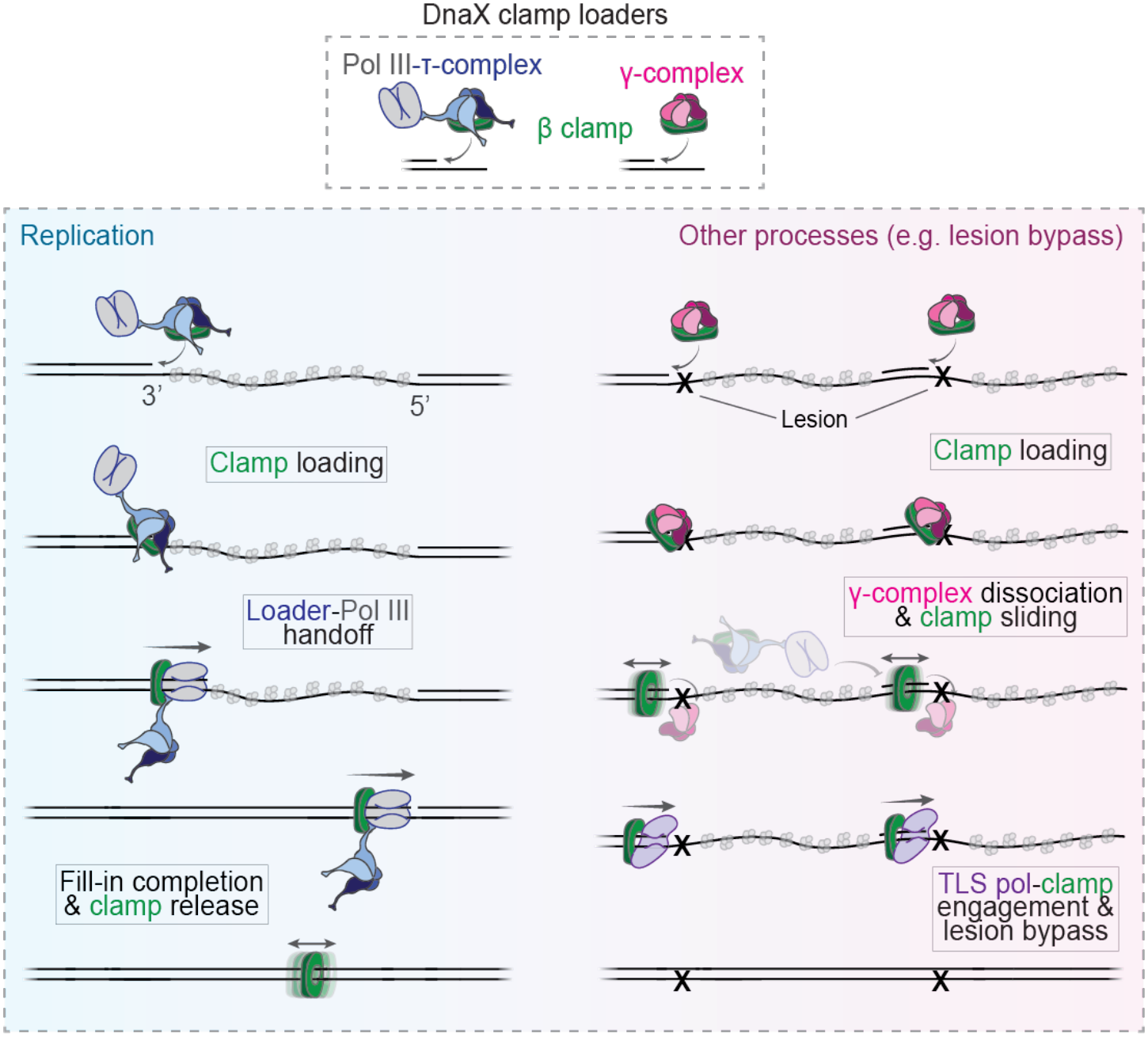
τ- and γ-complex mediate clamp loading for distinct functions. The DnaX clamp loaders, τ- and γ-complex, both load β clamps onto primer-template junctions but mediate different clamp fates. τ-complex, when bound to Pol III, couples clamp-loading to DNA synthesis by facilitating a loader-polymerase handoff at the 3’ junction, which safeguards efficient clamp usage and fill-in. Consequently, clamps diffuse on duplex DNA only when synthesis is complete. On the other hand, γ-complex loads freely diffusing clamps on duplex DNA that are uncommitted to replication. These clamps are available to be used in other processes such as during lesion bypass where they associate with TLS polymerases. As such, the DnaX clamp-loaders are functionally distinct, directing different clamp fates for various genomic processes.

Historically, γ has been thought to be a constituent of the replisome with the clamp-loader containing a τ/γ stoichiometry of 2:1 (τ_2_γδδ’χψ). This proposed “hybrid” τ/γ clamp-loader-polymerase complex would therefore localize two copies of Pol III at the replication fork, one each for the leading and lagging strand [6, 10]. However, substantial biochemical [12], single-molecule [25], and in vivo [13] evidence supports the model of a three-polymerase replisome at the fork, in which two of the three Pols operate to extend the multitude of Okazaki fragments. Thus, use of a three-Pol III-τ-complex for chromosome replication implies that γ is predominantly used to form a separate γ_3_δδ’χψ clamp-loader. The current study was conducted to compare the activities of the two clamp-loaders (τ_3_δδ’χψ and γ_3_δδ’χψ) [26]. Nevertheless, we cannot rule out the possibility that heterogeneous clamp-loader assemblies are possible and that a fraction of γ may still serve functions at the replisome.

Although γ is not necessary for cells under normal growth conditions, one previous study showed that γ-deficient *E. coli* strains are sensitized to UV irradiation and show reduced levels of damage-induced mutagenesis, suggesting γ functions in DNA repair, potentially by promoting TLS pathways [11]. In support of this conjecture, our study demonstrates that freely diffusing clamps loaded by γ-complex can engage with TLS polymerases at the 3’ junction. We speculate that γ-complex may be important to load β for repair factors at lesions induced by instances of heavy damage, under which the volume of clamps loaded by Pol III-τ-complex is insufficient to keep up with the high demands of repair machineries. Further studies investigating the role of γ in vivo are needed to determine the precise role of γ under damage conditions.

## RESOURCE AVAILABILITY

### Lead Contact

Further information and requests for resources and reagents should be directed to and will be fulfilled by the lead contact, Michael O’Donnell.

### Materials Availability

All unique materials and reagents from this study are available from the lead contact upon request, unless already stated to be deposited in Addgene.

### Data and Code Availability

Kymographs were processed and analyzed using a custom script that can be accessed on Github (https://github.com/lumicks/harbor/tree/main/Visualization/C-Trap%20.h5%20File%20Visualization%20GUI).

## ACKNOWLEDGEMENTS

We thank E. Beckwitt for the 100-nt gap DNA tether and members of the O’Donnell and Liu laboratories for their critical feedback. B.J.K. was supported by a Medical Scientist Training Program grant from the National Institute of General Medical Sciences of the National Institutes of Health under award number T32GM152349 to the Weill Cornell/Rockefeller/Sloan Kettering Tri-Institutional MD-PhD Program. This work was funded by NIH (R35GM148159 to M.E.O. and R01GM149862 to S.L.). S.L. acknowledges support from the Stavros Niarchos Foundation Institute for Global Infectious Disease Research. M.E.O. is supported by the Howard Hughes Medical Institute.

## AUTHOR CONTRIBUTIONS

G.N.L.C. conceived the project and performed the single-molecule experiments under the guidance of M.E.O. N.Y.Y. performed the ensemble clamp-loading experiments. D.Z. and R.E.G. purified the proteins. B.J.K. wrote the scripts for and assisted with single-molecule data analyses. S.L. assisted with single-molecule data analyses and interpretation. G.N.L.C. and M.E.O. wrote the manuscript with feedback from S.L.

## SUPPLEMENTAL FIGURES

**Figure S1.**
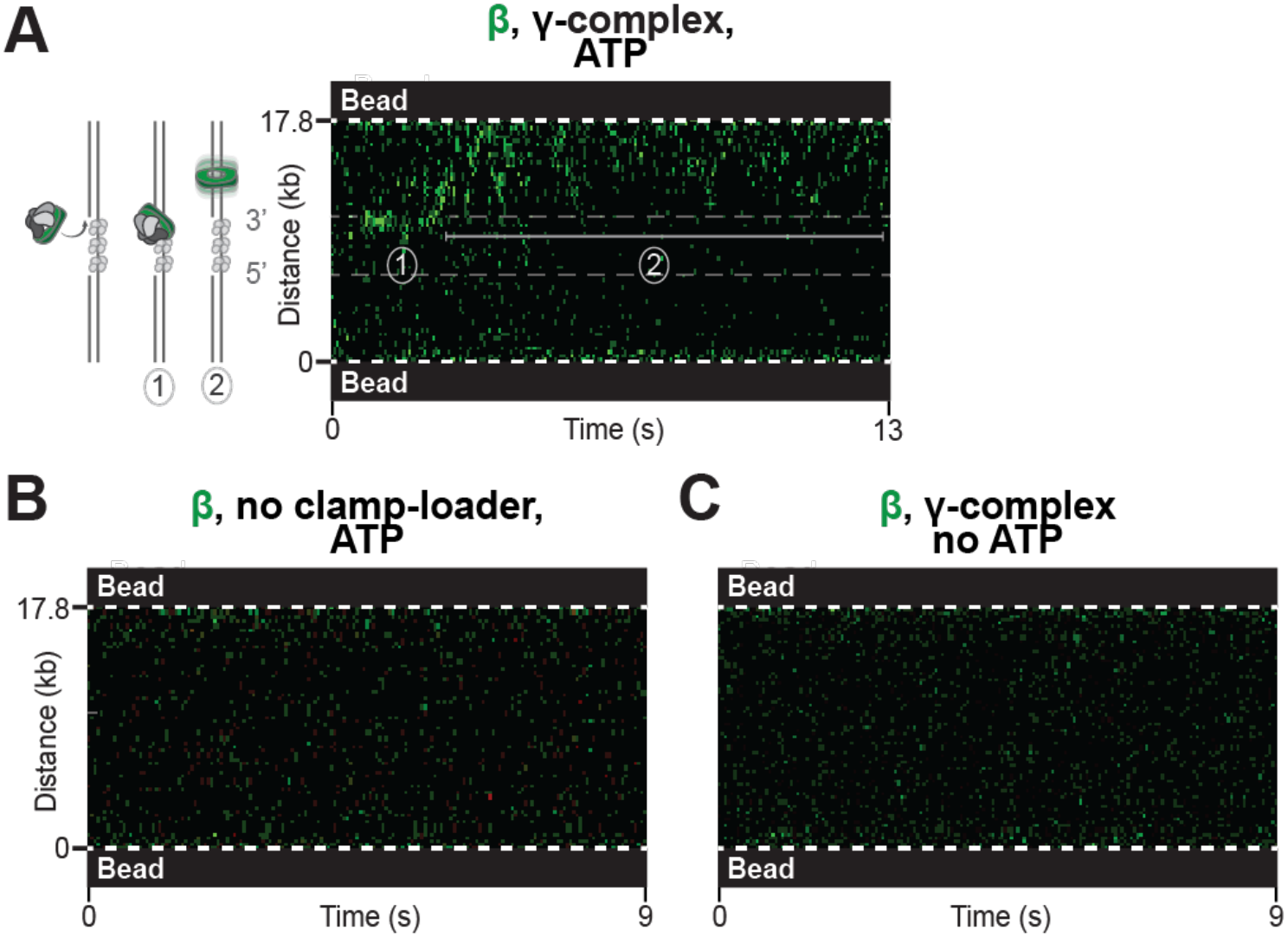
ATP and loader dependence of clamp-loading on gapped DNA. **A)** An example kymograph showing a 5-kb gapped DNA tether incubated with 1 nM LD555-β clamp, 1 nM γ-complex, 100 nM SSB, and 1 mM ATP. Stages of the reaction are annotated. **B**) An example kymograph obtained under the same conditions as (**A**) but in the absence of any clamp-loader. **C**) An example kymograph obtained under the same conditions as (**A**) but in the absence of ATP.

**Figure S2.**
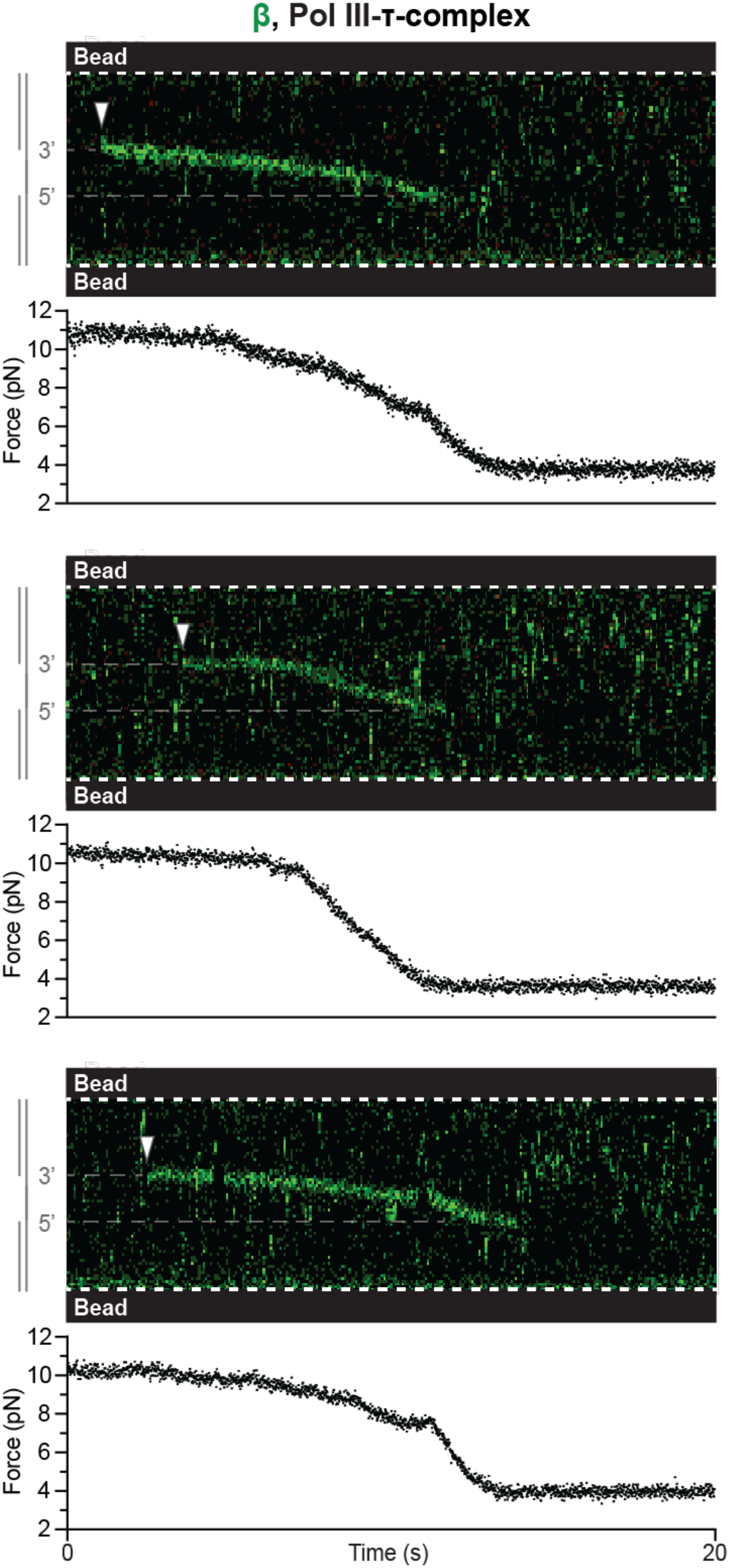
Additional examples of fill-in by Pol III-τ-complex. Three example kymographs (top) and the associated force (bottom) as a function of time when a gapped DNA tether was incubated with 1 nM LD555-β clamp, 1 nM Pol III-τ-complex, 100 nM SSB, 1 mM ATP, and 75 μM dNTPs. The white arrow denotes the first moment β clamp signal was detected at the 3’ junction of the gap.

**Figure S3.**
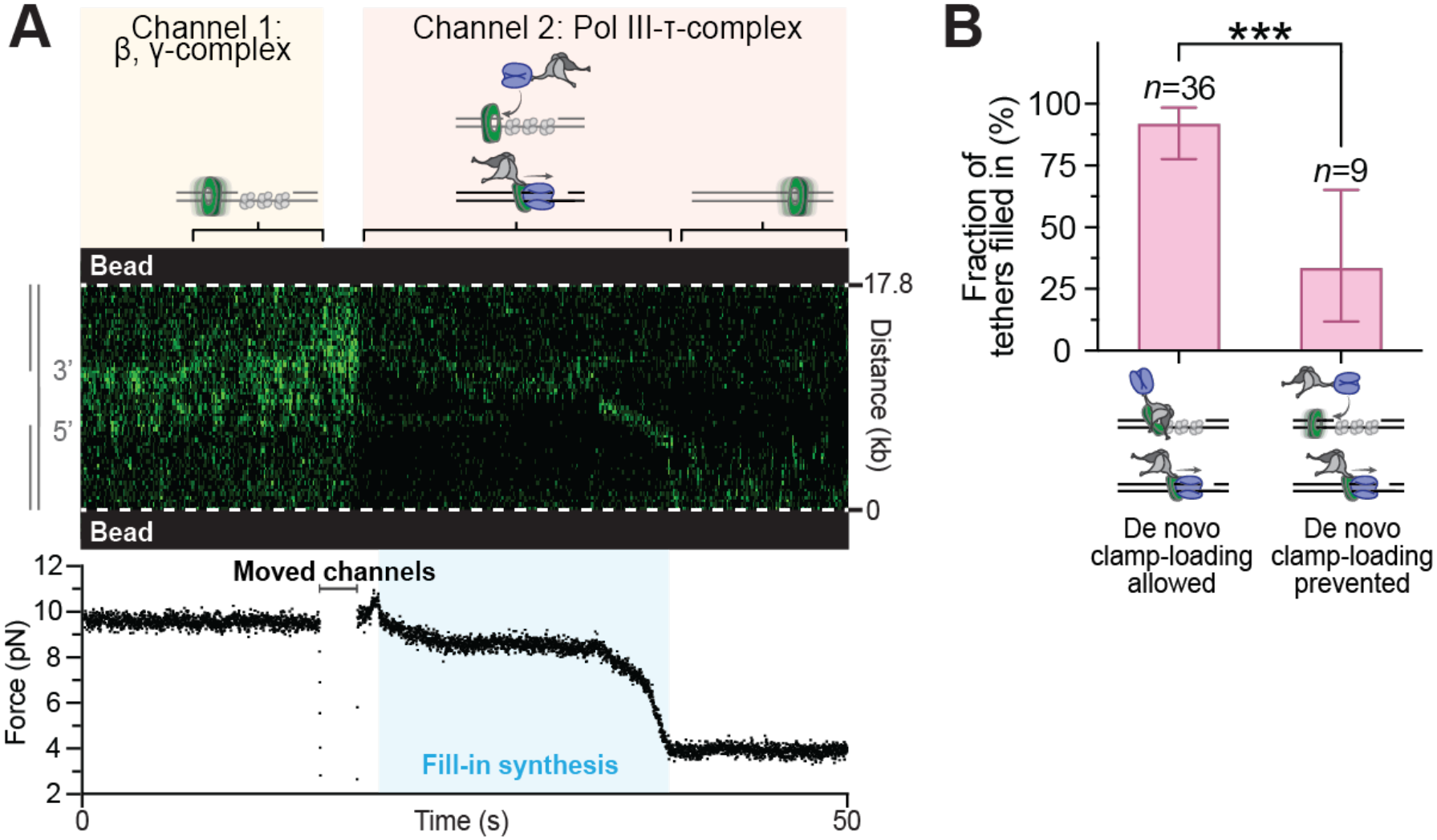
Clamps are not efficiently used for fill-in by Pol III-τ-complex when clamp loading and DNA synthesis are separated. **A)** An example kymograph (top) and the associated force (bottom) as a function of time. The 5-kb gapped DNA tether was first incubated in a channel containing 1 nM LD555-β clamp, 1 nM γ-complex, 100 nM SSB, and 1 mM ATP. Upon β signal appearing on the 3’ duplex arm, the tether was moved to a separate channel containing 1 nM Pol III-τ-complex, 1 mM ATP, and 75 μM dNTPs. In this setup, Pol III-τ-complex is forced to associate with a pre-loaded clamp. Stages of the reaction are annotated. **B**) Fraction of tethers that exhibited at least 200 nt of fill-in synthesis within 300 s when incubated with Pol III-τ-complex and β clamp in which de novo clamp-loading was allowed (left) or when Pol III-τ-complex was forced to engage with a pre-loaded clamp, and thus de novo clamp-loading was prevented (right). *n* denotes number of individual tethers examined. Error bars represent 95% confidence intervals using bootstrapping.

## METHODS

### Protein purification and labeling

#### τ- and γ-complexes

*E. coli* proteins were purified as previously described: τ and γ [27], δ and δ’ [28], χ and ψ [29]. γ-complex was reconstituted upon mixing γ, δ, δ’, χ, and ψ in a molar ratio of 5:3.3:3.3:5:5, and τ-complex was reconstituted similarly except substituting τ in place of γ. The resultant complexes were purified from unassembled subunits by applying the mixture to a MonoQ column equilibrated in buffer A (20 mM Tris-HCl pH 7.5, 10% glycerol, 1 mM DTT, 1 mM EDTA, 0.5 mM PMSF, 50 mM NaCl). The complexes were eluted with a 10-column volume gradient from 50 to 500 mM NaCl in buffer A. As previously described [6], free subunits and subassemblies eluted early and the fully assembled γ- or τ-complex eluted later, as indicated by analyzing fractions by SDS-PAGE. Peak fractions corresponding to γ_3_δδ’χψ or τ_3_δδ’χψ were pooled, concentrated by centrifugation, and aliquoted. Aliquots were snap frozen in liquid nitrogen and stored at -80 °C.

#### Pol III-τ-complex

Pol III-τ-complex was reconstituted as described previously [6]. Briefly, (Pol III)_3_-τ_3_δδ’χψ was formed by mixing τ_3_δδ’χψ with 6-fold molar excess of Pol III, incubating the mixture for 60 min at 15 °C, and then separating the assembly from excess Pol III by MonoQ column [6]. Peak fractions were analyzed by SDS-PAGE, pooled, concentrated by centrifugation, and aliquoted. Aliquots were snap frozen in liquid nitrogen and stored at -80 °C.

#### SSB

SSB was purified as described previously [30].

#### Fluorescent labeling

To obtain fluorescently labeled β clamp, a C333S and E84C mutant was purified to introduce an exposed cysteine for maleimide labeling. β clamp in buffer A (20 mM HEPES 7.5, 200 mM NaCl, 1 mM EDTA) was incubated at room temperature with 0.5 mM TCEP pH 7.0 for 30 min. 15-fold molar excess of LD555-MAL (Lumidyne Technologies) was added, and the protein was incubated at room temperature for 2 hours. The reaction was quenched by adding 1 mM β-mercaptoethanol. Excess dye was removed by Bio-Spin column (Bio-Rad) into buffer B (20 mM HEPES 7.5, 100 mM NaCl, 1 mM EDTA, 10% glycerol). Labeled protein was aliquoted and stored at -80 °C.

To obtain fluorescently labeled γ-complex, LD655-NHS ester (Lumidyne Technologies) was used to nonspecifically label the primary amines of γ-complex. Preferential N-terminal labeling of subunits was performed by labeling at low pH (7.0) in buffer A (20 mM HEPES 7.0, 300 mM NaCl, 1 mM EDTA). 8-fold molar excess of LD655-NHS was added and incubated at room temperature for 1 hour. The reaction was quenched with 20 mM Tris-HCl pH 7.0. Excess dye was removed by Bio-Spin column (Bio-Rad) into buffer B (20 mM Tris 7.5, 300 mM NaCl, 1 mM EDTA, 10% glycerol). Labeled protein was aliquoted and stored at -80 °C.

### Construction of the 91-mer gapped plasmid

To form a 91-mer ssDNA gap within a plasmid, we cut and removed a 91-nt section from pUC19 plasmid. This was performed as follows: pUC19 was digested with BspQI and PciI (New England Biolabs), and the products were separated in a 0.8% TBE agarose gel. The linear 2.5-kb fragment was extracted using a QIAEX II kit (Qiagen) and resuspended in TE buffer (10 mM Tris-Cl pH 7.5, 1 mM EDTA). The 2.5-kb DNA was recircularized upon ligating with a duplex DNA made by annealing two oligonucleotides (Integrated DNA technologies) with sequences (5’ to 3’):

Oligo 1: CATGTCCTCAGCATTTACACCATTTAAGAATGCAATTGAAATATAATATTACCTCAGCAAATAGAATAACAGTTGAATGCAATTTCATCATCAGTTAA

Oligo 2: GCTTTAACTGATGATGAAATTGCATTCAACTGTTATTCTATTTGCTGAGGTAATATTATATTTCAATTGCATTCTTAAATGGTGTAAATGCTGAGGA

The oligonucleotides were annealed and ligated into the 2.5-kb fragment using T4 DNA ligase (New England Biolabs). The circularized DNA was transformed into DH5α cells (Agilent Technologies) and plated on LB plates containing ampicillin (100 µg/mL). Colonies were picked and independently grown in 5 mL cultures of LB with 100 µg/mL ampicillin, mini-prepped using Wizard Preps (Promega), and screened by digesting with BbvCI (New England Biolabs) (correct recombinants showed linearization, while non-recombinant plasmid remained supercoiled). The resulting plasmid is referred to as NN3 (Addgene # 257528).

To generate the 91-mer ssDNA gap on the NN3 plasmid, 200 µg NN3 was multiply nicked on the same strand with 200 units of Nb.BbvCI, 200 units of Nt.BspQI, and 200 units of Nb.BsmI (New England Biolabs). The reaction was terminated upon addition of 24 mM EDTA, and the enzymes were heat-inactivated at 80 °C for 30 min. The consecutive nicks ensured the entire 91-mer could be removed by heating without denaturing the plasmid. Before the heat step, a 100-fold molar excess of each of four “anti-oligos” 1-4 were added. The anti-oligos are complementary to the four ssDNA fragments that melted off the multi-nicked NN3 plasmid at 80 °C. Their sequences are (5’ to 3’):

NN3 anti-oligo 1: CAATTTCATCATCAGTTAAAGC

NN3 anti-oligo 2: GCAAATAGAATAACAGTTGAATG

NN3 anti-oligo 3: CAATTGAAATATAATATTACCTCA

NN3 anti-oligo 4: GCATTTACACCATTTAAGAATG

After the mixture had been heated to 80 °C, the reaction was allowed to cool to room temperature, NaCl was added to 0.55 M, and then PEG-6000 (Biophoretics) was added to a final concentration of 7% (w/v). The reaction was incubated on ice for 25 min, then pelleted at 4 °C for 10 min at 8,000 x g. The supernatant was removed, and the pellet was washed with 70% ethanol at -20 °C, spun at 4 °C for 15 minutes, and the supernatant was removed. The pellet was air dried and resuspended in 500 µL of 5 mM Tris-Cl pH 8.0 and 0.1 mM EDTA.

### Ensemble clamp-loading assays on gapped DNA

The bulk clamp-loading assays were performed using ^32^P-β clamp (labeled at an N-terminal protein kinase site as previously described [31]), γ- or τ-complex, and the 91-mer gapped NN3 DNA (prepared as described above).

To load ∼one clamp per plasmid, 10 nM plasmid DNA, 43 nM SSB, 20 nM ^32^P-β, and 5 nM γ- or τ-complex was added to clamp-loading buffer (20 mM Tris-HCl pH 7.5, 0.1 mM EDTA, 40 μg/mL BSA, 4% glycerol, 5 mM DTT) supplemented with 8 mM MgCl_2_ and 2 mM ATP in a 100 μL reaction volume. Reactions were incubated for 5 min at 37 °C and gel filtered over 5-mL Bio-Gel A15m columns equilibrated and developed in clamp-loading buffer supplemented with 8 mM MgCl_2_ and 100 mM NaCl. Fractions of 180 μL were collected, and radioactivity in each fraction was analyzed by liquid scintillation.

To load ∼15 clamps per plasmid, 2 nM plasmid DNA and 54 nM ^32^P-β were used, and reactions were incubated for 10 min at 37 °C before loading onto gel filtration columns.

### Single-molecule experiments

#### Experimental setup

Single-molecule experiments were performed on a LUMICKS C-Trap instrument, which combines three-color confocal fluorescence microscopy with dual-trap optical tweezers. Data acquisition was conducted at room temperature and collected using LUMICKS Bluelake software version 1.6.16. Trap movement was operated using a computer-controlled stage in a flow cell containing 5 channels in which 1-3 were separated by laminar flow and used to capture two 4-µm streptavidin-coated polystyrene beads (Spherotech) and then tether a single piece of biotinylated DNA between them. The associated force was used to filter and validate that a single DNA tether was formed between beads.

To generate a gapped DNA tether (Biotinylated DNA Hybrid purchased from LUMICKS Store), the dsDNA construct containing two defined nicks was pulled to high forces (∼60 pN) in a no-salt buffer (Tris-HCl pH 8.0). After several seconds at high force, the tether was relaxed, flow was turned off, and successful generation of the gapped tether was confirmed by the resultant force-distance curve. The gapped DNA tether was held ∼1.5 pN for each clamp-loading or fill-in assay.

Flow was turned off when collecting data and visualizing protein behavior, and channels 4 and 5 contained proteins as described for each assay. For assays monitoring fill-in synthesis, the distance between the beads was held constant, and the resultant force change was recorded as a measurement of fill-in rate and completion.

#### Fluorescence detection

LD555 and LD655 fluorophores were excited by two laser lines at 532 and 638 nm, respectively. Confocal line scanning at 200 ms/line through the center of each bead was used to generate kymographs.

For single-molecule clamp-loading experiments, proteins of the specified concentrations were incubated in a clamp-loading buffer (50 mM HEPES pH 7.6, 80 mM potassium glutamate, 12 mM magnesium acetate, 0.1 mg/mL BSA, 5 mM DTT, and 1 mM ATP). For fill-in experiments, the clamp-loading buffer was supplemented with 75 μM dNTPs.

### Quantification and statistical analysis

#### Single-molecule data analysis

Kymographs were processed and analyzed using a custom script (https://github.com/lumicks/harbor/tree/main/Visualization/C-Trap%20.h5%20File%20Visualization%20GUI) that incorporates tools from the lumicks.pylake Python library and other Python modules (Numpy, Matplotlib and Pandas) to generate tracked lines using the kymotracker greedy algorithm.

Statistical analysis for the specified single-molecule experiments was performed using a bootstrapping approach as described previously [19]. For experiments with *N* DNA tethers, a bootstrap sample of size *N* was generated by randomly selecting DNA tethers from the original sample with replacement. The desired statistic was calculated for this bootstrap sample. A total of 10,000 bootstrap samples were generated to create a distribution of sample statistics where the percentiles of such distribution define the limits for a confidence interval. Two-sample hypothesis testing with bootstrap was performed as outlined in [32].

### Statistical analysis

Errors reported in this study represent standard error of the mean (SEM). *P* values were determined from two-tailed Mann-Whitney U tests for comparison between two conditions using Prism 10 (GraphPad). ns, *p* > 0.05; ∗*p* ≤ 0.05; ∗∗*p* ≤ 0.01; and ∗∗∗*p* ≤ 0.001.

